# Comparing fixed and resampled audio masks for audiovisual emotion recognition when gap timing varies by emotion class

**DOI:** 10.64898/2026.12.10.773045

**Authors:** Xiaoming Zhang, Fan Zhang, Qikai Zhang

## Abstract

Even when a speaker’s face remains visible, an audio gap can mask a stressed word or a final rise in pitch. We asked whether changing which emotions tend to receive early or late gaps alters the relative performance of fixed-gap training and gap resampling. We compared two training strategies on the same recordings, keeping the video intact and matching the duration of synthetic audio loss for each utterance in each epoch. One strategy kept a permanent gap at a position assigned according to emotion class. The other sampled a gap position independently of emotion each epoch and masked that interval in the complete recording. When the association used to assign the permanent gaps reversed at test time, resampling yielded higher macro-F1 on CREMA-D (67.53% versus 52.57%), RAVDESS (61.49% versus 42.21%), and EmotionTalk (49.51% versus 37.14%). When the association persisted, fixed-gap training performed better on CREMA-D and RAVDESS, the two corpora evaluated under both conditions. On CREMA-D and RAVDESS, we also reassigned gap positions among utterances of the same emotion across epochs, preserving the count at each position within each class. Relative to leaving each gap fixed, reassignment produced a larger gain when the initial positions depended on emotion than when they were approximately balanced within each class. Across six equally weighted test positions, the difference between these gains was 4.89 percentage points on CREMA-D and 6.25 on RAVDESS. Even at the same duration of audio loss, a test that preserves the training association can favor a different strategy from one that reverses it.

## 1 Introduction

Changes in pitch and vocal intensity convey emotion in speech [1]. A speaker’s facial expression provides context for interpreting those changes [2, 3]. When the audio cuts out, the face can remain visible throughout. Moving an audio gap from the beginning to the end of the same utterance changes which vocal cues survive, even when the video and the duration of the gap stay the same.

Across a corpus, even the same overall frequency of early gaps can conceal different patterns by emotion. Suppose each utterance has the same gap duration in two versions of a corpus, and half the utterances in each version receive early gaps. Early gaps could be more common in angry utterances than in happy ones in the first version, and more common in happy utterances in the second. Previous studies have varied the rate of frame loss, masked segments at random, or introduced bursts of missing frames [4–6]. Here, we vary which emotions receive early gaps between training and testing. This changes the missingness mechanism while keeping the recordings and their labels fixed [7, 8].

Whether the original audio is available matters when constructing the training examples. A permanent gap in an archived recording conceals the same speech in every epoch. With a complete recording, moving the gap can expose speech masked in an earlier epoch. Chen and Zhang resampled masks during training and used complete features as reconstruction targets [9]. We use it to compare two ways of masking the same amount of speech per epoch and ask whether their ranking holds when the association between emotion and gap timing reverses.

We compared fixed-gap training and gap resampling separately on CREMA-D, RAVDESS, and EmotionTalk [10–12]. The paired classifiers used the same architecture, training utterances, and intact videos. One kept each utterance’s gap at an emotion-dependent position. The other drew a position independently of emotion in each epoch. Both were tested on the same masked recordings from held-out speakers, alongside an independently trained video-only classifier. CREMA-D and RAVDESS allowed us to compare preservation and reversal while holding the total count at each of six gap onsets constant. On EmotionTalk, we evaluated reversal only.

This comparison changes two properties of training at once. A recording can contribute different speech across epochs, and an emotion class can receive a different distribution of gap positions. To vary which speech was available while holding those frequencies fixed, we ran a second experiment on CREMA-D and RAVDESS. We redistributed gap onsets only among utterances of the same emotion, so gaps could move within recordings while each class retained its original count at every onset.

## 2 Related work

In multimodal emotion recognition, a missing input can be an entire modality or a short interval within an utterance. To handle the loss of an entire modality, Zhao et al. estimated its representation from the observed modalities [13]. In conversational emotion recognition, Nguyen et al. combined missing-feature estimation with graph attention to incorporate information from surrounding utterances [14]. Miyoshi et al. used learnable queries to extract and fuse features directly from incomplete inputs [15]. When only a short interval of speech is missing, the model can still draw on both the intact video and the speech surrounding the gap.

Studies of local interruptions have examined how recognition varies with the amount of signal loss and its temporal pattern. On CREMA-D and RAVDESS, Chochlakis et al. independently masked 400-ms segments in the audio and video streams and used a masked autoencoder to estimate the missing features [4]. Goncalves et al. evaluated random frame loss in one stream while keeping the other intact [5]. In a later study, they used a two-state Markov model to simulate bursts of simultaneous audio and video loss [6].

Training studies also differ in whether a masked interval can reappear. SpecAugment masks time intervals in acoustic features computed from available speech recordings [16]. In multimodal emotion recognition, Chen and Zhang compared masks generated before training with masks sampled during training, using complete features as reconstruction targets [9]. Wang et al. studied a similar distinction for whole modalities in a sentiment-analysis preprint [17]. Across four benchmarks, they either resampled the available modalities each time an example was presented or kept the same modalities available throughout training. For a local audio gap, access to the original recording determines whether a later epoch can expose the missing interval.

A separate question concerns the distribution of gaps across the corpus. Missing-data theory distinguishes the data-generating process from the mechanism that determines which observations are available [18]. Zhou et al. studied domain adaptation when this mechanism differs between source and target domains [7]. Zhu et al. examined prediction when the mask distribution changes while the joint distribution of complete features and labels remains stable [8]. Our tests retain the same recordings and emotion labels across conditions and change how often each emotion receives an early gap.

The distinction matters when interpreting a gain from resampling. Keeping the number of early and late gaps fixed across a corpus still allows some emotions to receive more early gaps than others. Fixing the count at every onset within each emotion, as we do in the reassignment experiment, lets us vary which parts of individual recordings remain available without changing those class-specific counts.

## 3 Materials and methods

### 3.1 Experimental design, corpora, and speaker splits

We used existing audiovisual recordings from CREMA-D, RAVDESS, and EmotionTalk. We did not recruit participants, collect new recordings, or seek separate ethics review for this secondary analysis. Processing logs document access to CREMA-D and RAVDESS recordings on 21 November 2026 and to EmotionTalk recordings on 22 November 2026. The authors had access to recordings in which speakers could be recognizable from their faces or voices.

Within each corpus we trained two audiovisual classifiers on the same utterances, with the same architecture and complete videos. In the fixed-gap strategy (B0), each utterance permanently lost three consecutive speech segments. Emotion class determined the probability that this main gap began early or late. In the resampling strategy (M0), we drew one of six possible onsets uniformly for each utterance in each epoch, independently of emotion. Fig 1 shows the resulting audio and video inputs for one training utterance.

**Fig 1.**
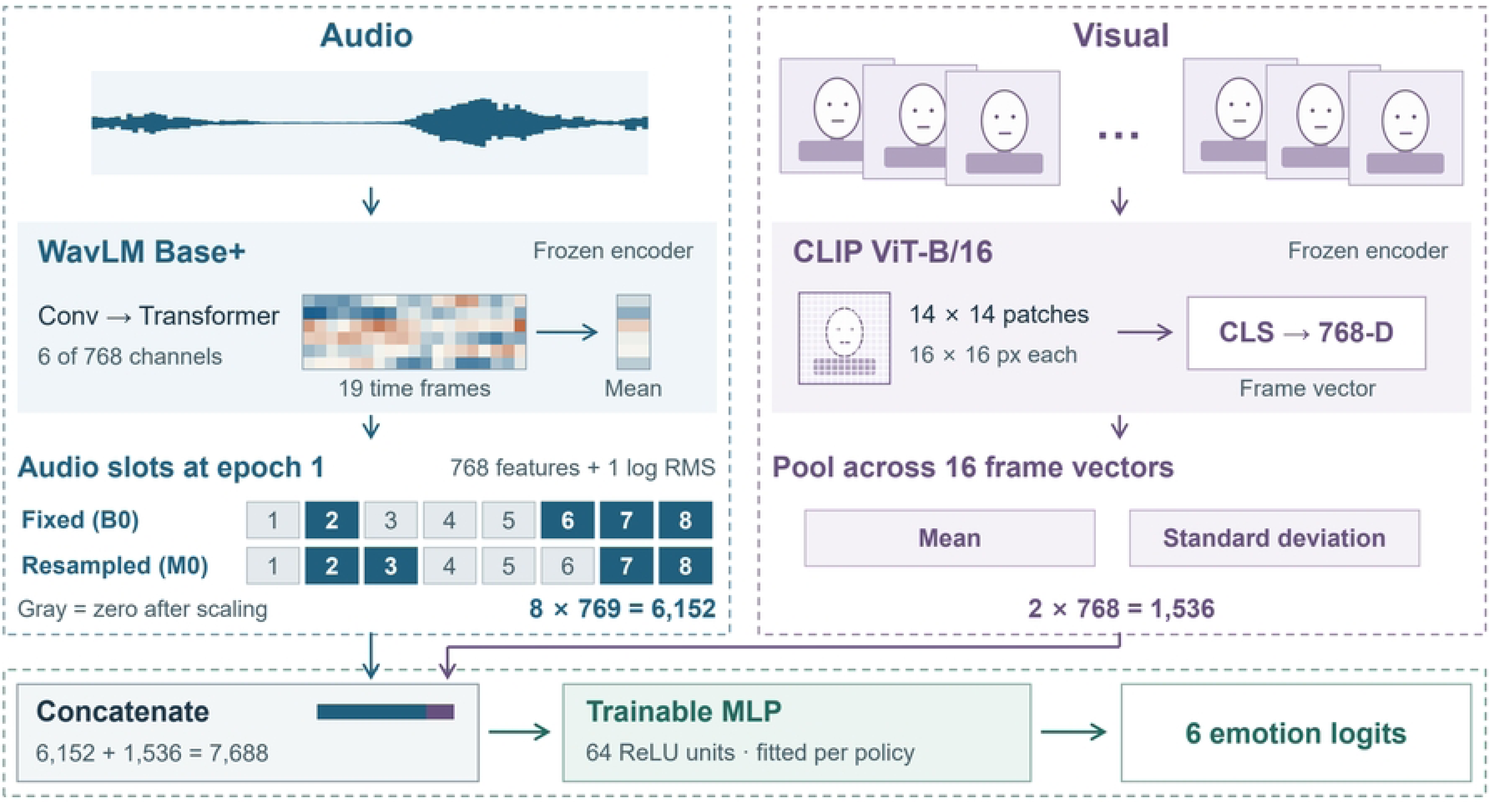
Audiovisual feature fusion under fixed and resampled audio gaps. In the first epoch, each classifier retained four of the eight segments from CREMA-D training utterance T00001 [10] after masking three consecutive segments and one additional segment. The waveform and WavLM feature map show segment 3, which the resampling classifier retained. The video frames and the patch grid are schematic. Both classifiers used the same features extracted from the original video and learned separate weights.

We report the difference in macro-F1 between M0 and B0 in percentage points. It includes both the change in speech available from an individual utterance across epochs and the change in onset frequencies within each emotion. Section 4.3 describes the comparison that holds the latter fixed.

We retained six emotion classes across the three corpora: anger, disgust, fear, happiness, neutral, and sadness. The CREMA-D and RAVDESS labels denote the emotions that actors were instructed to express [10, 11]. We included 7,409 CREMA-D utterances with paired audiovisual features and official MP3 audio. The remaining 33 lacked paired features. For RAVDESS, we retained speech recordings and their corresponding videos and excluded the calm and surprise classes. For EmotionTalk, a corpus of acted Chinese dialogues, we used the official multimodal turn-level emotion labels and excluded surprise [12].

Training, validation, and test speakers were disjoint within each corpus (Table 1). Speakers 02 and 13 appeared in both the official EmotionTalk validation and test sets. To maintain speaker independence and preserve complete dialogues, we kept recording groups connected by shared speakers in the same split and assigned both overlapping speakers to the test set. The training, validation, and test sets contained 475, 112, and 155 conversations, respectively. The six test speakers belonged to two connected groups of dialogue partners.

**Table 1.** Utterances per split, with speaker counts in parentheses.

| Corpus | Training utterances | Validation utterances | Test utterances |
|---|---|---|---|
| CREMA-D | 4,485 (55) | 1,468 (18) | 1,456 (18) |
| RAVDESS | 528 (12) | 176 (4) | 352 (8) |
| EmotionTalk | 11,342 (9) | 2,704 (4) | 3,543 (6) |

Earlier results on CREMA-D and RAVDESS informed the design of the three-corpus comparison. The original RAVDESS and EmotionTalk protocols treated the deletion-matched contrast as secondary and used a redraw policy with exactly three missing segments for their primary comparison. We specified the six-class EmotionTalk protocol before fitting. An earlier seven-class study had used its development speakers for model selection and evaluated the same test-speaker population.

### 3.2 Audio gap construction and matched masking

We divided each waveform into eight consecutive segments of equal sample count and discarded any trailing remainder. The main gap spanned three segments (37.5% of the segmented waveform) and could start at six positions. We call starts at segments 1–3 early and starts at segments 4–6 late.

In the initial B0 training assignment, utterances labeled anger, disgust, or fear more often received early gaps. Those labeled happiness, neutral, or sadness more often received late gaps. The three training seeds within each corpus shared this assignment. At test time, we varied the proportion of early gaps in each class to examine sensitivity to changes in the association between gap position and emotion class. On CREMA-D and RAVDESS, we evaluated conditions that preserved, approximately removed (the unlinked condition), or reversed the initial association. On the held-out EmotionTalk test set, we evaluated only the reversed association.

For the initial B0 assignment and the corresponding test conditions, each split of *N* utterances contained *H* = ⌊*N/*2⌋ early gaps. Let *n_y_* denote the number of utterances of class *y*. We set *g_y_* = +1 for anger, disgust, and fear and *g_y_* = −1 for the remaining classes. We used *s* = +1 for the initial assignment and the preserved association, *s* = 0 for the unlinked condition, and *s* = −1 for reversal. On CREMA-D and RAVDESS, a common offset adjusted the baseline probabilities *r_y_* so that the class-specific early-gap probabilities *p_y_* met the total quota.

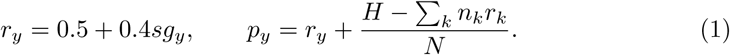

On EmotionTalk, class imbalance could cause the additive adjustment in Eq. (1) to produce probabilities outside [0, 1]. We therefore used the logistic function *σ* and chose a common intercept *b* to meet the same quota.

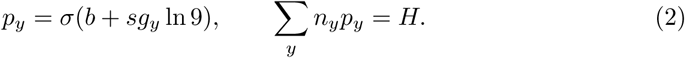

Under Eq. (2), the target odds ratio for an early gap in the *g_y_*= +1 group relative to the *g_y_* = −1 group was 81 for the initial assignment and 1*/*81 under reversal. For both assignment rules, we converted the expected counts *n_y_p_y_* to integer quotas using the largest-remainder method. We shuffled utterances within each class and assigned early and late gaps according to these quotas. We then shuffled the early and late groups separately and cycled through the three specific onsets in each group.

During paired training across the three corpora, B0 could access only the five speech segments outside its fixed main gap. M0 could access all eight segments before masking in each epoch. Both models could mask one additional segment with probability *ρ*. To match the duration of audio retained for the same utterance in the same epoch, the two models shared a Bernoulli draw *A_ie_*, where *i* indexes utterances and *e* indexes epochs. When *A_ie_* = 1, we generated one random ordering of the eight positions. Each model masked its first still-visible segment in that ordering. Let 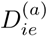 denote the set of masked positions under strategy *a*. The number of masked segments satisfied

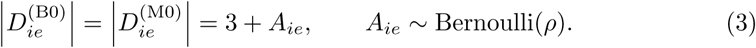

Thus, for a given utterance and epoch, each model retained four segments or each retained five. Their positions could differ. Section 4.1 gives the selection rule for *ρ*. Fig 2 follows the utterance in Fig 1 across epochs to show which positions each model received.

**Fig 2.**
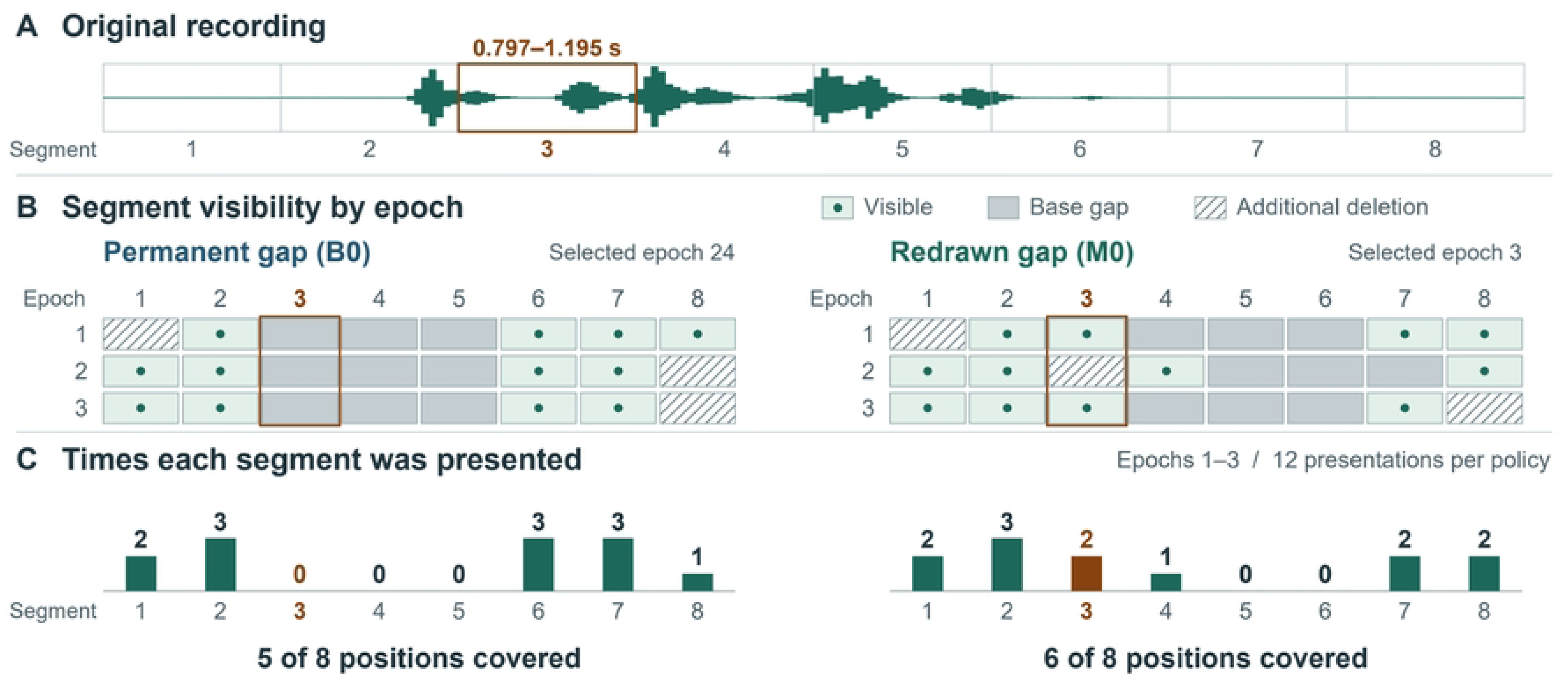
Speech segments available across epochs for the utterance in Fig 1. (A) Waveform of CREMA-D utterance T00001, with segment 3 marked. (B) Segments retained in each epoch, reconstructed from the training masks for seed 20260929. (C) By epoch 3, the earlier of the two selected checkpoints, both models had received 12 segment presentations. These covered five distinct positions under fixed gaps and six under resampling.

At test time we applied only the three-segment main gap. For each masked utterance, both models received the same intact video and the same five speech segments. On CREMA-D and RAVDESS, all three conditions had identical overall counts at each onset. In the unlinked condition, the proportion of early gaps ranged from 49.77% to 50.20% across CREMA-D classes and was 50% in every RAVDESS class. These proportions describe the early and late groups. The frequencies of individual onsets within either group could still differ by emotion. Table 2 gives the early-gap proportions in fixed-gap training and in the preserved and reversed test conditions. We used test labels only to assign masks and score predictions.

**Table 2.**
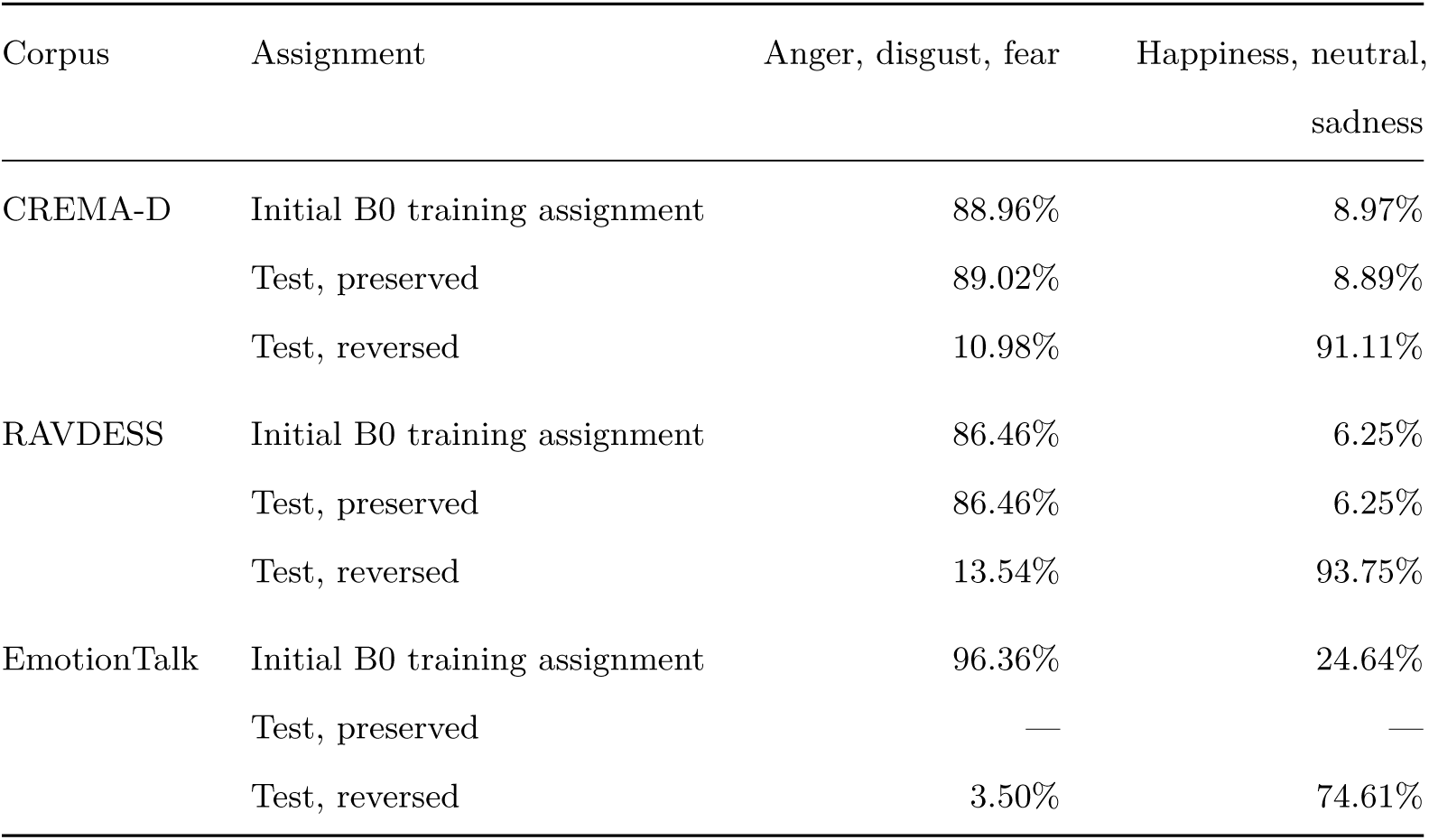
Percentage of utterances with early gaps within each emotion group. Training values are from the initial B0 assignment. Test values are means over eight mask draws. A dash denotes an unevaluated condition.

| Corpus | Assignment | Anger, disgust, fear | Happiness, neutral, sadness |
|---|---|---|---|
| CREMA-D | Initial B0 training assignment | 88.96% | 8.97% |
|  | Test, preserved | 89.02% | 8.89% |
|  | Test, reversed | 10.98% | 91.11% |
| RAVDESS | Initial B0 training assignment | 86.46% | 6.25% |
|  | Test, preserved | 86.46% | 6.25% |
|  | Test, reversed | 13.54% | 93.75% |
| EmotionTalk | Initial B0 training assignment | 96.36% | 24.64% |
|  | Test, preserved | — | — |
|  | Test, reversed | 3.50% | 74.61% |

### 3.3 Segment encoding and audiovisual classification

We used a frozen WavLM Base+ encoder to process each speech segment independently so that its representation depended only on the waveform within that segment [19]. The encoder received 16-kHz mono audio. We decoded CREMA-D and RAVDESS audio at 16 kHz before segmentation. For EmotionTalk, we segmented the waveform at its native sampling rate and resampled each segment separately. We passed the normalized segment through the encoder and averaged the final-layer features over valid frames. We then appended the log root-mean-square amplitude of the unnormalized waveform, yielding a 769-dimensional audio vector.

The two models shared a video representation for each utterance. We sampled 16 frames and encoded them individually with a frozen CLIP ViT-B/16 encoder [20]. When the target face could be located reliably, we cropped the face and its surrounding region. We used the full frame when detections were insufficient or the target face was ambiguous. Concatenating the elementwise mean and population standard deviation of the 16 frame-level class-token vectors yielded a 1,536-dimensional video vector.

We standardized audio and video separately. The two models shared audio standardization parameters estimated only from the five segments initially visible under B0 in each training utterance. Video standardization parameters were estimated from training videos only. Let *h_ij_* denote the standardized audio vector at position *j* when visible in utterance *i*, and let *v_i_* denote its standardized video vector. The classifier input under strategy *a* in epoch *e* was

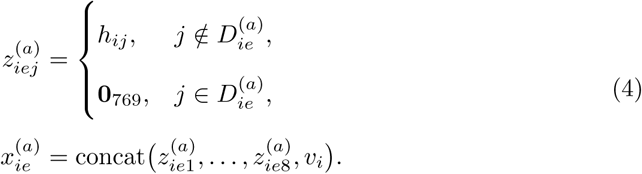

The eight audio vectors retained their original temporal order. Masked positions held zero vectors after standardization, making gap locations available to the classifier. The concatenated vector had 8 × 769 + 1,536 = 7,688 dimensions. It passed through a hidden layer of 64 ReLU units and an output layer that produced six emotion logits. To compare audiovisual predictions with those from intact video alone, we also trained a video-only classifier that received *v_i_* and used the same hidden width.

## 4 Experimental setup

Within each corpus, we paired the two training runs by seed. We selected checkpoints on validation speakers and scored both models on the same masked recordings from test speakers. The unit of resampling for the confidence intervals was the test speaker.

### 4.1 Paired training and model selection

Each B0–M0 pair shared its parameter initialization and minibatch order. Training was scheduled for 24 epochs, with each utterance presented once per epoch. We minimized unweighted cross-entropy using AdamW with a weight decay of 0.001 and a batch size of up to 256 [21]. For each corpus and training seed, we first selected a learning rate from 0.0003, 0.001, and 0.003 using B0 with *ρ* = 0. With the learning rate fixed, we selected the additional masking probability *ρ* from 0%, 25%, and 100%. M0 used both selected settings. We selected a checkpoint for each model separately on the validation set (Table 3).

**Table 3.**
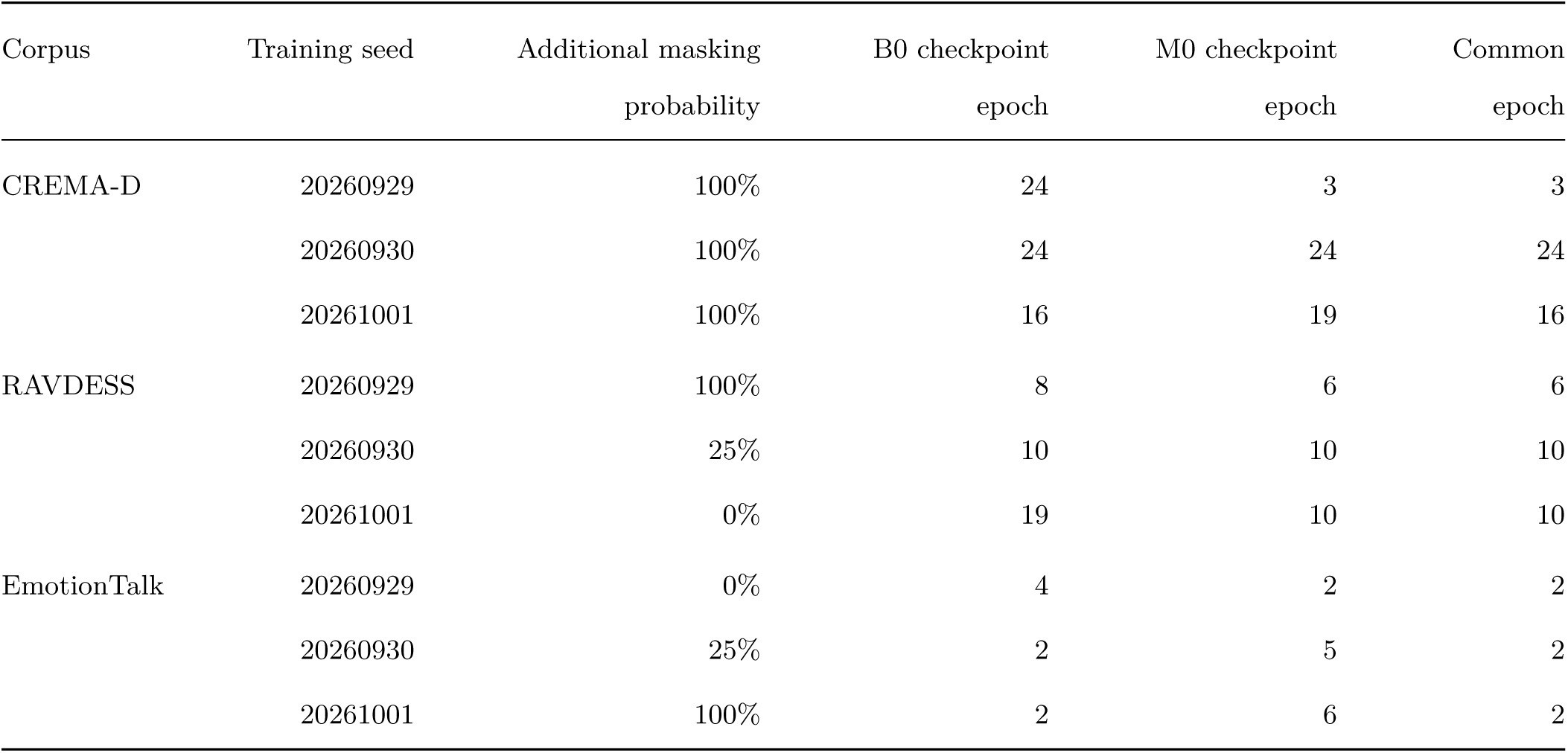
Additional masking probabilities and checkpoint epochs selected on the validation set. The common epoch is the earlier checkpoint within each pair and is used to compare recognition performance and speech coverage after equal numbers of training epochs.

Each validation utterance had one fixed gap spanning three consecutive speech segments. All audiovisual models shared the same mask for that utterance. For M0, the validation mask was applied during the forward pass on CREMA-D and RAVDESS. On EmotionTalk, the corresponding features had already been zeroed. To estimate performance under different associations from the same validation predictions, we weighted the confusion matrix by emotion class and onset group. Let *n_y_* denote the number of validation utterances in class *y*, and let *n_y,f_* denote the number belonging to onset group *f* (early or late) within that class. Applying the assignment rules in Section 3.2 to the validation class counts yielded the target probability *p_c_*(*f* | *y*) under condition *c*. The weight of utterance *i* in the corresponding confusion matrix was

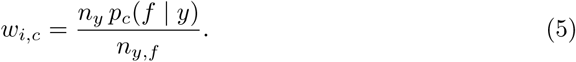

For each candidate audiovisual model, we calculated a weighted validation macro-F1 under the preserved, unlinked, and reversed conditions. We selected the candidate whose lowest score was highest. For the video-only classifier, we used ordinary validation macro-F1 to choose the learning rate and checkpoint.

This estimator assumes that the utterances and specific onsets observed within each combination of emotion class and onset group represent that combination under the target assignment. All 12 combinations were observed in each corpus, although their sizes varied. The smallest groups contained 19, 1, and 2 utterances on CREMA-D, RAVDESS, and EmotionTalk, respectively. Under reversal, a few utterances received large weights. The effective validation sample sizes, calculated as 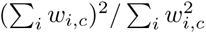, were 179.36, 18.67, and 241.44, respectively.

### 4.2 Paired scoring and uncertainty estimation

After model selection, we evaluated B0 and M0 on identical test utterances and masks. For each test condition specified in Section 3.2, the two models shared eight mask draws per training seed. The primary metric was six-class macro-F1, the arithmetic mean of the six class-specific F1 scores [22]. Let the rows and columns of the confusion matrix *Q* denote true and predicted classes, respectively. With *Q_y·_* and *Q_·y_* denoting the corresponding row and column totals, we calculated

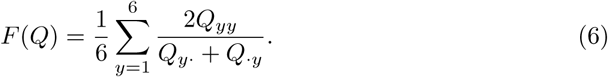

We assigned an F1 score of zero to any class with a zero denominator. Let 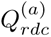 denote the confusion matrix for strategy *a*, training seed *r*, mask draw *d*, and test condition *c*. We first computed the difference in macro-F1 between M0 and B0 within each seed and mask draw. We then averaged the paired differences over three seeds and eight draws. The strategy difference under condition *c*, expressed in percentage points, was

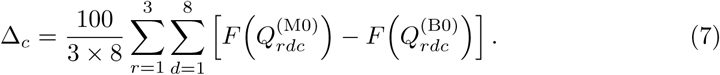

On CREMA-D and RAVDESS we also evaluated every test utterance at all six onsets. Within each training seed, we scored macro-F1 separately at each onset and averaged the six scores with equal weight.

We drew 10,000 paired bootstrap samples of test speakers with replacement [23]. Whenever a speaker was sampled, we retained all utterances and masked versions for that speaker. All models and training seeds shared the same speaker sample in each replicate. We recomputed the paired score difference from the confusion matrices for each replicate. The 2.5th and 97.5th percentiles gave a pointwise 95% interval for each comparison. These intervals quantify test-speaker sampling uncertainty conditional on the fitted models and test masks. Supplementary Table S1 reports variation across training seeds.

In post hoc analyses, we assessed how reversing the association between gap position and emotion class changed the relative performance of the two strategies by calculating Δ_reversed_ − Δ_preserved_ on CREMA-D and RAVDESS. Within each bootstrap replicate, we used the same sample of test speakers to score both strategies under both conditions. We also calculated class-specific recall and six-class unweighted average recall (UAR) on all three corpora, first scoring each seed and mask draw separately and then averaging. The six EmotionTalk test speakers formed two groups connected by dialogue partnerships. We calculated the strategy difference separately within each group (Supplementary Table S2).

The two validation-selected checkpoints in a pair could occur at different epochs. As a post hoc check, we compared both models at the earlier checkpoint (the common epoch in Table 3), when each had received the same cumulative number of segment presentations per utterance. We retained the original learning rate, masking budget, training order, and test masks. Supplementary Table S5 describes how we recovered the intermediate checkpoints and reports the results.

### 4.3 Initial gap assignment and within-class reassignment

To vary the gap within a recording while holding the onset counts fixed within each emotion, we crossed two initial assignments with two training strategies in a separate 2 × 2 experiment on CREMA-D and RAVDESS.

One initial assignment linked gap onset to emotion class according to Eq. (1). The other preserved the total count at each onset while distributing each class’s utterances as evenly as possible across the six onsets. Under each initial assignment, the fixed group retained the original onset for each utterance throughout training. The reassignment group permuted onsets among utterances of the same class from the second epoch onward. The two reassignment groups used the same permutation of utterances in each epoch. This procedure preserved every class-specific onset count while allowing an individual utterance to receive its original onset again.

Within each initial assignment, the two strategies received identical inputs in the first epoch and used the same audio standardization parameters, estimated from the five initially visible segments per training utterance. The fixed-gap classifier could use only these five segments. The reassignment classifier could draw five segments each epoch from all eight independently encoded segments. All four settings used the same complete videos, initialization, minibatch order, and learning rate (0.001). We used the training durations from the earlier fixed-gap experiment, 6 epochs on CREMA-D and 11 on RAVDESS. Three assignment seeds crossed with three training seeds gave nine fits per setting and corpus. Fits with the same assignment seed shared an onset schedule.

For each initial assignment, we calculated the reassignment gain by subtracting macro-F1 under fixed onsets from macro-F1 under reassigned onsets. To quantify how the initial assignment affected this gain, we subtracted the gain under within-class balanced assignment from the gain under class-dependent assignment and reported the difference in percentage points. Earlier results on both corpora informed the design of this comparison. We defined the contrast before fitting the class-dependent reassignment group, froze its predictions before scoring, and reused the results for the other three groups. We used the equally weighted six-onset score from Section 4.2 and averaged the gain differences across the nine matched fits. Each bootstrap replicate used the same sample of test speakers across all four groups, fits, and masked versions. For the preserved, unlinked, and reversed conditions, we reported the mean score over eight mask draws for each condition.

### 4.4 Speech-segment coverage from training-mask replay

We replayed the B0 and M0 training masks for all three corpora. Each time a segment appeared, it counted as one presentation. A position counted toward coverage only on its first appearance for that utterance.

Let 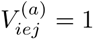 if strategy *a* retained segment *j* of utterance *i* in epoch *e*, and 0 otherwise. Through epoch *t*, the cumulative number of presentations of position *j*, 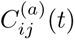, and the number of distinct positions covered for utterance *i*, 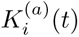, were

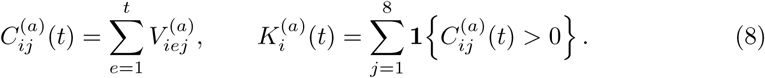

We compared the number of distinct positions, 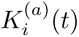, at the common epoch in Table 3, when both models had seen the same number of segment presentations per utterance (see Fig 2 for an example). We also counted presentations up to each model’s selected checkpoint and through all 24 epochs. Because minibatch inputs were not archived, we reconstructed these counts from the mask schedules. An independent replay matched the masks regenerated by the training program after fitting.

Figs 1 and 2 were prepared in WPS Presentation. The result figures were prepared in OriginPro 2025b. OpenAI Codex (GPT-6) assisted with the figure layout and plotting scripts.

### 4.5 Energy-based gap assignment and fusion-head comparisons

On CREMA-D and RAVDESS we also compared fixed gaps assigned by local speech energy with a control that permuted those assignments. For each recording, we calculated the log mean-square energy of the six candidate windows and standardized the values within that recording. The energy-based group drew one onset from a mixture of a uniform distribution (20%) and a softmax distribution over standardized energies (80%, slope +2). We sampled uniformly when the window energies were nearly equal. The control group permuted the sampled onsets across recordings, preserving the total count at each onset. Both groups kept their assigned gaps fixed throughout training and used the training durations and nine matched seed combinations from Section 4.3.

Both primary contrasts used macro-F1 under the permuted assignment minus macro-F1 under the energy-based assignment. The first compared the models using uniformly sampled test onsets. The second compared each model’s lowest score across three test conditions. Test onsets favored high-energy windows, were sampled uniformly, or favored low-energy windows, with slopes of +2, 0, and −2, respectively. For each fit, we averaged eight draws within each condition and took the lowest of the three means. We recomputed this minimum in every speaker bootstrap replicate. The balanced six-onset evaluation provided a secondary comparison.

We compared seven fusion heads on the CREMA-D development set using the same archived masks. Four classified the concatenated features directly. These comprised a linear classifier, two single-hidden-layer classifiers with 64 or 128 units, and a classifier with two 64-unit hidden layers. The remaining three used the same segment projection architecture followed by position-wise processing, temporal convolution, or self-attention [24, 25].

The additional masking probability had already been selected using all 18 development speakers. We divided these speakers into two folds of nine, selected the learning rate and checkpoint on one fold, generated predictions for the other, and then exchanged folds. After pooling the held-out predictions, we scored each training seed by its lowest estimated macro-F1 across the preserved, unlinked, and reversed conditions. To qualify for test-set evaluation, a temporal head had to meet the prespecified criteria under both fixed-gap training and gap resampling. Its mean gain over each comparator, the position-wise control and the original 64-unit multilayer perceptron, had to reach at least 2 percentage points. It also had to outperform both comparators for every training seed.

## 5 Results and discussion

In the comparisons below, a positive M0 − B0 difference means that resampling the training gaps yielded higher test macro-F1. Both classifiers received the same masked test audio and intact video.

### 5.1 Recognition performance across test associations

When the association between emotion class and early versus late gaps was reversed at test time, M0 achieved higher macro-F1 than B0 on all three corpora (Table 4). The gains were 14.96 percentage points (pp) on CREMA-D, 19.27 pp on RAVDESS, and 12.37 pp on EmotionTalk. When the association used to train B0 was preserved, the ranking changed. B0 outperformed M0 by 5.67 pp on CREMA-D and 5.22 pp on RAVDESS. EmotionTalk was evaluated only under reversal.

**Table 4.** Test macro-F1 for fixed-gap training (B0), gap resampling (M0), and the independent video-only classifier under the reversed and preserved associations.

| Corpus | Test condition | B0 (%) | M0 (%) | Video only (%) | M0 − B0 (pp) |
|---|---|---|---|---|---|
| CREMA-D | Reversed | 52.57 | 67.53 | 61.26 | +14.96 |
|  | Preserved | 73.09 | 67.42 | 61.26 | −5.67 |
| RAVDESS | Reversed | 42.21 | 61.49 | 65.55 | +19.27 |
|  | Preserved | 69.24 | 64.02 | 65.55 | −5.22 |
| EmotionTalk | Reversed | 37.14 | 49.51 | 45.95 | +12.37 |

Each model was evaluated at its validation-selected checkpoint. Paired differences were calculated from unrounded scores.

B0 was more sensitive to reversal than M0. From the preserved to the reversed condition, B0 macro-F1 fell by 20.53 pp on CREMA-D and 27.03 pp on RAVDESS. M0 gained 0.11 pp on CREMA-D and lost 2.54 pp on RAVDESS. In the post hoc paired comparison, the M0-minus-B0 difference shifted in favor of resampling by 20.64 pp [19.11, 22.19] on CREMA-D and 24.49 pp [20.28, 28.33] on RAVDESS.

M0 also outscored B0 in the unlinked condition, where early and late gaps occurred at similar rates within each emotion (Table 5). In a separate evaluation, every utterance appeared at all six onsets. Averaging the six onset-specific macro-F1 scores with equal weight gave M0 an advantage of 5.38 pp on CREMA-D and 8.73 pp on RAVDESS.

**Table 5.** Test macro-F1 in the unlinked condition and across all six gap onsets.

| Corpus | Test condition | B0 (%) | M0 (%) | M0 − B0 [95% CI] (pp) |
|---|---|---|---|---|
| CREMA-D | Unlinked | 62.92 | 67.00 | +4.09 [2.90, 5.31] |
|  | All six onsets | 61.92 | 67.30 | +5.38 [4.23, 6.69] |
| RAVDESS | Unlinked | 55.67 | 62.73 | +7.05 [4.68, 9.39] |
|  | All six onsets | 53.67 | 62.40 | +8.73 [6.29, 11.01] |

In the unlinked condition, early and late gaps occurred at approximately equal rates within each emotion class. The final column gives differences in percentage points calculated from unrounded scores, with pointwise 95% CIs from paired bootstrap resampling of test speakers.

Under reversal, M0 scored 6.26 pp above the independent video-only classifier on CREMA-D and 3.56 pp above it on EmotionTalk (Fig 3A). On RAVDESS, M0 gained 19.27 pp over B0 but scored 4.06 pp below video alone. The paired interval for M0 minus video, [−13.05, 4.34] pp, allowed either a loss or a gain (Supplementary Table S7). On EmotionTalk, both dialogue groups favored M0 over video (Supplementary Table S2). With only six test speakers in two connected groups, resampling individual speakers may understate uncertainty if partners’ predictions are correlated.

**Fig 3.**
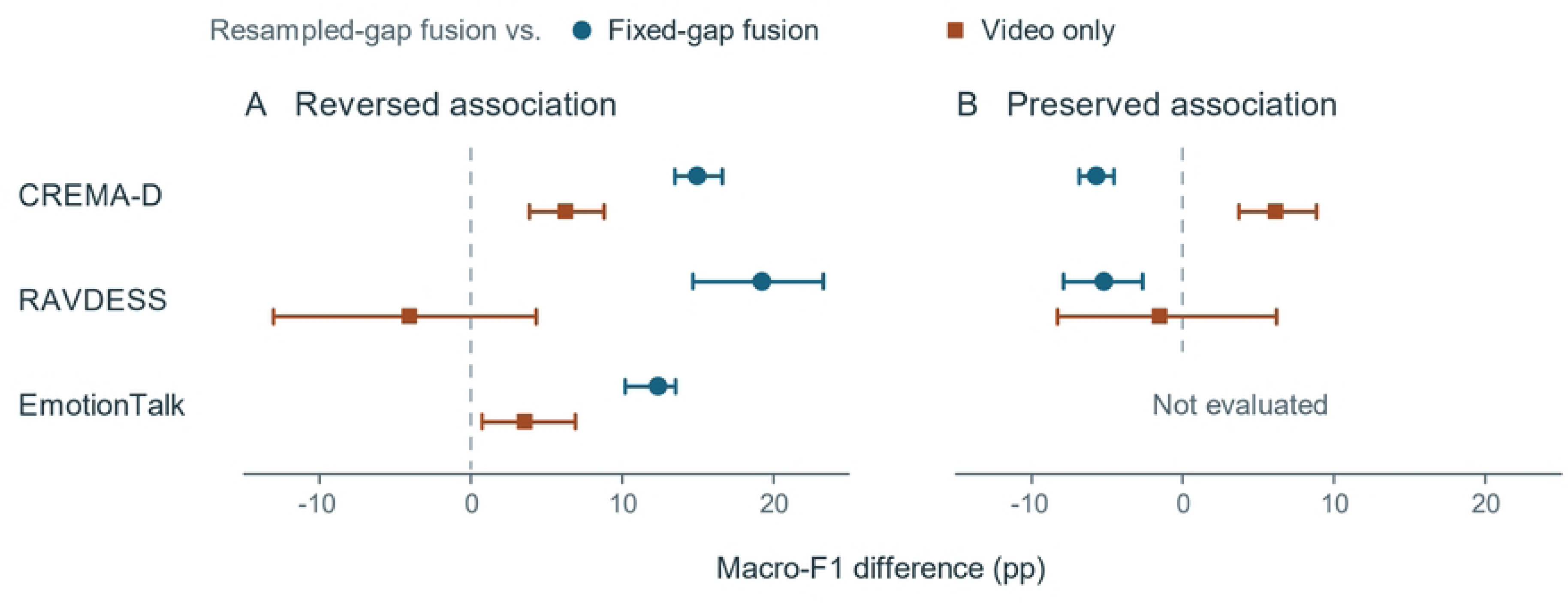
Paired macro-F1 differences under reversal (A) and preservation (B). Circles show M0 minus B0, and squares show M0 minus the video-only baseline. Horizontal bars indicate pointwise 95% CIs from paired bootstrap resampling of test speakers. EmotionTalk was evaluated only under reversal.

Under reversal, the estimated recall difference favored M0 for every emotion class in all three corpora. Unweighted average recall (UAR) was higher for M0 than for B0 by 15.32 pp on CREMA-D, 20.86 pp on RAVDESS, and 11.55 pp on EmotionTalk. Under the preserved association, the direction of the recall difference varied by emotion class (Supplementary Table S4).

All three training seeds yielded the rankings in Table 4 at the individually selected checkpoints (Supplementary Table S1). The rankings also held for every seed at the common training epochs in Table 3. On EmotionTalk, for example, M0 outperformed B0 by 9.64 pp when all three pairs were compared at epoch 2. The difference was 12.37 pp at the individually selected checkpoints (Supplementary Table S5).

Corruption benchmarks vary the level of signal loss [26], and chunk-masking experiments vary which portions of speech or text are available [27]. On CREMA-D and RAVDESS, reallocating early and late gaps among emotions reversed the ranking of the two training strategies even though the test utterances, gap durations, and total counts at each onset stayed the same. The intervals condition on the fitted models and test masks. The three training seeds shared one initial assignment per corpus.

### 5.2 Gains from gap reassignment at fixed within-class onset counts

The advantage under reversal in Table 4 could reflect both the changing speech available from each recording and the changing frequencies of gap positions within each emotion. In the four-way comparison (Section 4.3), only recordings of the same emotion could exchange onsets. We could therefore compare moving a gap with keeping it fixed under either initial assignment, with each class’s six onset counts held constant.

Across the six equally weighted test onsets, reassignment helped more when the initial positions depended on emotion (Table 6B). The difference between reassignment gains under class-dependent and balanced assignment was 4.89 pp [4.08, 5.72] on CREMA-D and 6.25 pp [4.33, 8.89] on RAVDESS. It was positive in all nine matched fits on each corpus (Supplementary Table S6). The highest absolute macro-F1, however, came from balanced assignment followed by reassignment, at 67.64% on CREMA-D and 65.00% on RAVDESS (Table 6A).

**Table 6.** Effects of initial onset assignment and within-class reassignment on test macro-F1.

| **A. Test macro-F1 (%) under the four training settings** |  |  |  |  |  |
|  |  | Class-dependent |  | Within-class balanced |  |
| Corpus | Test condition | Fixed | Reassigned | Fixed | Reassigned |
|---|---|---|---|---|---|
| CREMA-D | All six onsets | 58.21 | 64.02 | 66.73 | 67.64 |
|  | Preserved | 72.88 | 72.98 | 66.21 | 67.20 |
|  | Unlinked | 59.82 | 64.77 | 66.50 | 67.33 |
|  | Reversed | 46.65 | 56.15 | 67.23 | 67.96 |
| RAVDESS | All six onsets | 52.56 | 60.77 | 63.04 | 65.00 |
|  | Preserved | 70.19 | 68.74 | 63.91 | 65.84 |
|  | Unlinked | 54.82 | 61.04 | 62.85 | 64.66 |
|  | Reversed | 39.25 | 53.97 | 62.46 | 64.36 |
| **B. Reassignment gains under the two initial assignments (pp)** |  |  |  |  |  |
| Corpus | Test condition | Class-dependent gain | Balanced gain | Gain difference [95% CI] |  |
| CREMA-D | All six onsets | +5.81 | +0.92 | +4.89 [4.08, 5.72] |  |
|  | Preserved | +0.10 | +1.00 | −0.90 [−1.83, −0.02] |  |
|  | Unlinked | +4.95 | +0.83 | +4.11 [3.07, 5.05] |  |
|  | Reversed | +9.50 | +0.73 | +8.77 [7.78, 9.82] |  |
| RAVDESS | All six onsets | +8.22 | +1.96 | +6.25 [4.33, 8.89] |  |
|  | Preserved | −1.45 | +1.93 | −3.38 [−5.30, −1.86] |  |
|  | Unlinked | +6.22 | +1.81 | +4.41 [2.08, 7.28] |  |
|  | Reversed | +14.72 | +1.90 | +12.82 [9.34, 17.10] |  |

Models were trained for 6 epochs on CREMA-D and 11 epochs on RAVDESS. Each setting crossed three assignment seeds with three training seeds. In panel B, each gain is the reassigned score minus the corresponding fixed score. The gain difference is the class-dependent gain minus the within-class balanced gain. Differences were calculated from unrounded scores and are expressed in percentage points. Intervals are pointwise paired test-speaker bootstrap intervals.

With class-dependent training onset counts held fixed, the effect of reassignment still varied with the test association. Under reversal, within-class reassignment increased macro-F1 by 9.50 pp [8.65, 10.52] on CREMA-D and 14.72 pp [12.47, 17.60] on RAVDESS. Under preservation, the corresponding gains were 0.10 pp [−0.69, 0.87] and −1.45 pp [−3.52, 0.34]. Both preservation intervals included zero.

The main comparison used validation-selected checkpoints and allowed additional training masking. The four settings in Table 6 used fixed training horizons and five visible segments on every pass. Subtracting effects across the two experiments would mix differences in training duration and deletion budget with differences in gap assignment.

### 5.3 Speech-position coverage at matched presentation counts

The mask replay covered 1,177,560 paired utterance–epoch observations. In each pair, B0 and M0 received the same number of segments from the utterance that epoch. Because validation selected different checkpoint epochs for seven of the nine model pairs, we counted distinct positions at the earlier checkpoint in each pair. This also matched the cumulative number of presentations.

At the common epoch, M0 covered more distinct speech positions per utterance, on average, than B0 in all nine pairs (Fig 4). Averaged across the three training seeds, M0 covered an additional 2.63 positions per utterance on CREMA-D, 2.93 on RAVDESS, and 1.46 on EmotionTalk.

**Fig 4.**
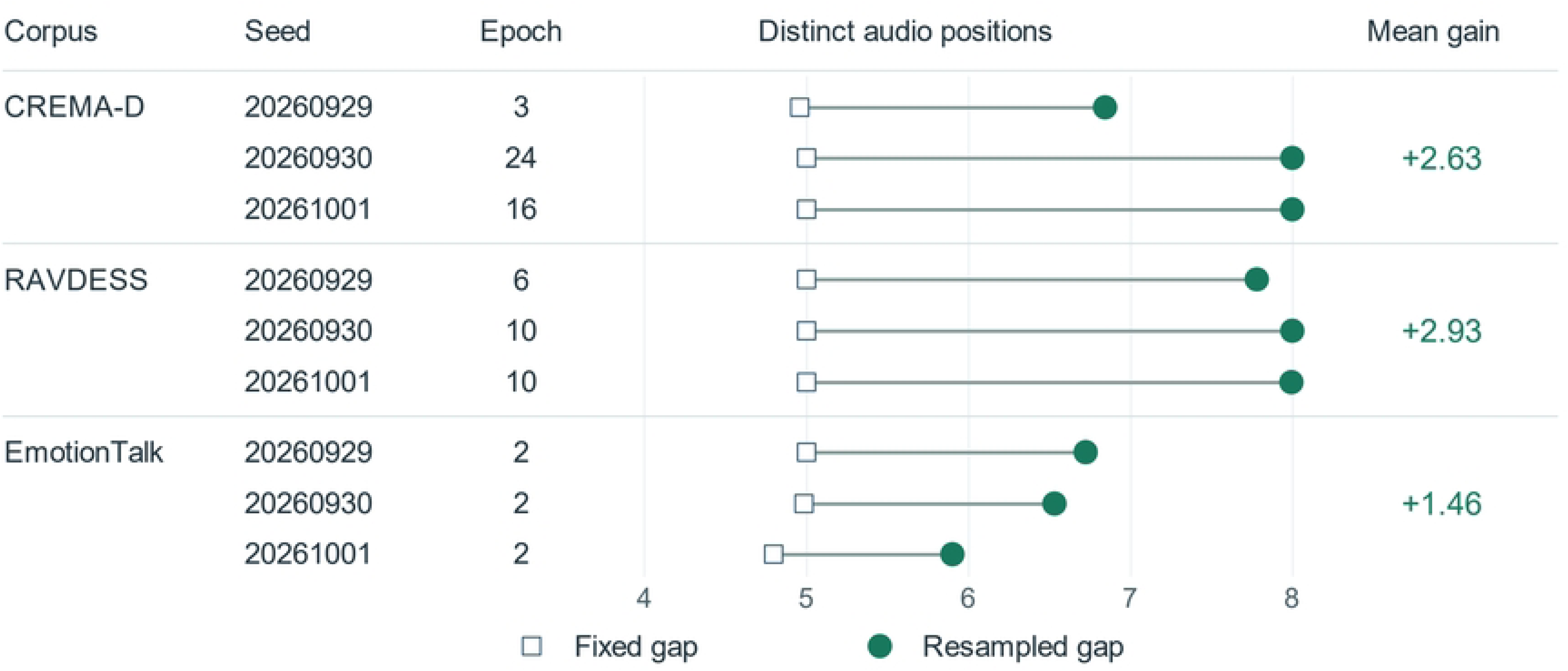
Speech-position coverage at matched cumulative presentation counts. Each point gives the mean number of distinct positions presented at least once per training utterance. Lines connect B0 (open square) and M0 (filled circle) for the same training seed. The right column gives the mean number of additional positions covered by M0 across the three seeds.

On EmotionTalk, the proportion of training utterances for which M0 had observed all eight positions increased with training. This proportion was 19.90% at epoch 2, 66.42% at the individually selected M0 checkpoints, and 100% at epoch 24. These proportions were calculated within seed and averaged across the three seeds. Supplementary Fig S1 shows the corresponding trajectory for the mean number of distinct positions.

A silent interval and a stressed syllable each count as one segment in the replay. It establishes which positions became available, but cannot tell us which sounds contributed to a higher score. Moving a gap changes both its location and the surviving speech, so these comparisons alone cannot establish whether a classifier relied on gap location as a shortcut [28].

### 5.4 Energy-based gap assignment and fusion-head comparisons

We next asked whether the assignment of permanent gaps mattered when local speech energy made high-energy windows more likely to be removed. The control permuted the sampled onsets among recordings, preserving the total count at each onset. With uniformly sampled test onsets, the macro-F1 difference (permuted minus energy-based) was 0.45 pp [−0.25, 1.17] on CREMA-D and 0.29 pp [−1.57, 2.12] on RAVDESS. Both intervals included zero.

On CREMA-D, permuting the onsets increased the lowest macro-F1 across the three energy-based test conditions by 1.77 pp [0.73, 2.64]. It also increased mean macro-F1 across the six equally weighted test onsets by 0.81 pp [0.18, 1.39]. On RAVDESS, the corresponding differences were −0.01 pp [−1.30, 1.67] for the lowest score and 0.42 pp [−1.26, 2.16] for the six-onset mean. On RAVDESS, both intervals included gains and losses.

These energy-based comparisons concern the placement of a permanent gap. Neither training group resampled its gaps across epochs.

The energy comparison used the original classifier. We assessed alternative fusion heads separately on CREMA-D development speakers, ranking seven heads by their lowest macro-F1 across the three association conditions, averaged across seeds. Under B0, the temporal convolution head ranked first (59.42%). Under M0, the linear classifier ranked first (66.89%). The original 64-unit multilayer perceptron scored 52.60% and 65.19%, respectively (Supplementary Table S3). Under B0, the temporal convolution and self-attention heads improved on the position-wise control by 1.99 pp and 0.05 pp on average, respectively. Neither temporal head met the criteria for test-set evaluation in Section 4.5.

Earlier studies of whole-modality loss found that recognition performance could depend on how the streams were fused [29] or how the available streams were identified [30]. All held-out audiovisual comparisons in this study used the original 64-unit fusion head. We trained and tested it separately within each corpus. It leaves open how a model trained on one corpus would perform on another [31].

## 6 Conclusions

On CREMA-D and RAVDESS, fixed-gap training gave higher macro-F1 when the emotions that tended to receive early gaps in training also tended to receive them at test. When that association reversed, resampling the gaps each epoch gave higher macro-F1 on both corpora. Resampling also performed better on EmotionTalk under reversal, the only condition evaluated there.

Reassigning gaps among utterances of the same emotion also improved recognition under reversal on CREMA-D and RAVDESS, even though each class retained the same number of gaps at every onset. Evaluations of local audio loss with intact video should therefore report how gap timing varies by emotion class in both training and testing, alongside the duration of missing speech.

## Data and code availability

https://github.com/zxmnjtech/mer-audio-missingness

## Declaration of generative AI and AI-assisted technologies in the manuscript preparation process

The authors used ChatGPT to improve the clarity and organization of the manuscript.

## Supporting information

**S1 Appendix. Supplementary results and training coverage.** Tables S1–S7 and Fig S1 report seed-level results, sensitivity analyses and coverage trajectories.

**S1 File. Speaker-level scoring and coverage replay.** Counts, scoring scripts and archived outputs for the main comparisons (`reviewer_reproduction.zip`).

**S2 File. Within-class gap reassignment.** Scoring and training code and speaker-level counts for the four training conditions (`factorial_reproduction.zip`).

**S1 Data. Signal-energy controls.** Estimates and intervals for the energy-based comparisons (`energy_controls.csv`).

